# From Electric Field to Ictal EEG: A Patient-Specific Network Model of Electroconvulsive Therapy Seizures

**DOI:** 10.64898/2026.12.04.771418

**Authors:** Zhi-De Deng

## Abstract

Electroconvulsive therapy (ECT) induces a generalized seizure with a spatially heterogeneous electric field, but how that field initiates, propagates, and terminates the seizure is unknown. We coupled a finite-element model of one participant’s right unilateral ECT field to a network model built from the same participant’s connectome, augmented with thalamocortical relay projections. Each thalamus also ran a corticothalamic loop, fitted to resting and anesthetized EEG, that supplied background activity until it seized and relayed the seizure. Calibrated with temporal and amplitude features and map-informed relay targets, the model was tested against high-density ictal EEG of the threshold and treatment seizures. It reproduced the titration outcome, the slowing ictal rhythm, early right lateralization, and abrupt termination into postictal suppression, and approximated the seizure durations. After the first 30 s, it also formed the recorded frontal-midline pattern that the field-only map lacked. In virtual lesions this field depended on the thalamus: removing the thalamus turned it lateral but barely changed recruitment. Recruitment instead required interhemispheric connections, and a simulated callosotomy delayed leftward spread. While the framework does not establish clinical dosing, it provides a platform for testing how individualized fields and connectivity shape ECT seizures.

## I. Introduction

Electroconvulsive therapy (ECT) remains the most effective treatment for severe and treatment-resistant depression [1], but its cognitive side effects depend on electrode placement and stimulus dose [2]. Clinicians individualize the dose relative to the seizure threshold, the least charge that induces a generalized seizure, estimated by a stimulus titration procedure [3]. Titration reveals how much charge is needed, but not where it acts. Finite-element models estimate where: electrode placement, current, and anatomy shape electric fields that exceed the neural activation threshold across brain volumes [4], [5]. These models characterize the field but not the seizure that ensues.

Seizure initiation, propagation, and termination can be simulated using the Epileptor model [6], which, when coupled across regions, reproduces seizure recruitment [7]. The Virtual Brain (TVB) embeds such networks in a structural connectome [8], [9]. With this framework, patient-specific networks have been stimulated *in silico* to estimate epileptogenic patterns [10]. ECT poses a different problem: widespread, titrated stimulation induces a seizure in a patient without epilepsy. Here we couple one participant’s ECT field to an Epileptor network built on that participant’s connectome, test the model against high-density ictal EEG, and use virtual lesions to generate hypotheses about seizure mechanisms.

## II. Methods

### A. Participant and data

The participant had major depressive disorder and received right unilateral (RUL) ECT under a research protocol (NCT02351843) approved by the Duke University Health System IRB, after written informed consent. Pre-treatment MRI (3-T GE MR750) included a 1-mm T1-weighted scan and two 2-mm diffusion runs (*b* = 1000 s/mm^2^, 87 directions; *b* = 2500 s/mm^2^, 60 directions). ECT was delivered under general anesthesia with a MECTA SpECTrum 5000Q stimulator (800-mA, 0.3-ms pulses). For titration, pulse pairs at 20 Hz (40 pulses/s) were delivered in trains of increasing duration: a 1-s train (9.6 mC) evoked no seizure, and a 2-s train (19.2 mC) evoked one. Treatment followed at six times the threshold charge (4-s train of pulse pairs at 60 Hz, 120 pulses/s; 115.2 mC). During the session, EEG was recorded with a 62-channel Brain Products system at 5 kHz; seven channels (no signal, artifacts, prior interpolation, or missing electrode positions) were excluded from analysis.

### B. E-field model and connectome

A head model was built with SimNIBS 4.6 (`charm`) [11] (Fig. 1a–d). RUL electrodes (5-cm discs) were positioned using d’Elia landmarks, and the field was computed at 800 mA with the finite-element method [12] and anisotropic tissue conductivity (volume-normalized, *b* = 1000 run). Median field magnitude was computed within 68 Desikan–Killiany cortical [13] and 14 FreeSurfer subcortical regions, which also defined the 82 connectome nodes. QSIPrep preprocessed the diffusion data [14] (Fig. 1e–g); MRtrix3 [15] generated 5 million anatomically constrained streamlines from the *b* = 2500 run, and SIFT2 weighted them [16]. Edge weights were log(1 + *w*_*ij*_) of the summed SIFT2 weights *w*_*ij*_, normalized to their maximum; tract lengths set delays at 4 m/s.

**Fig 1.**
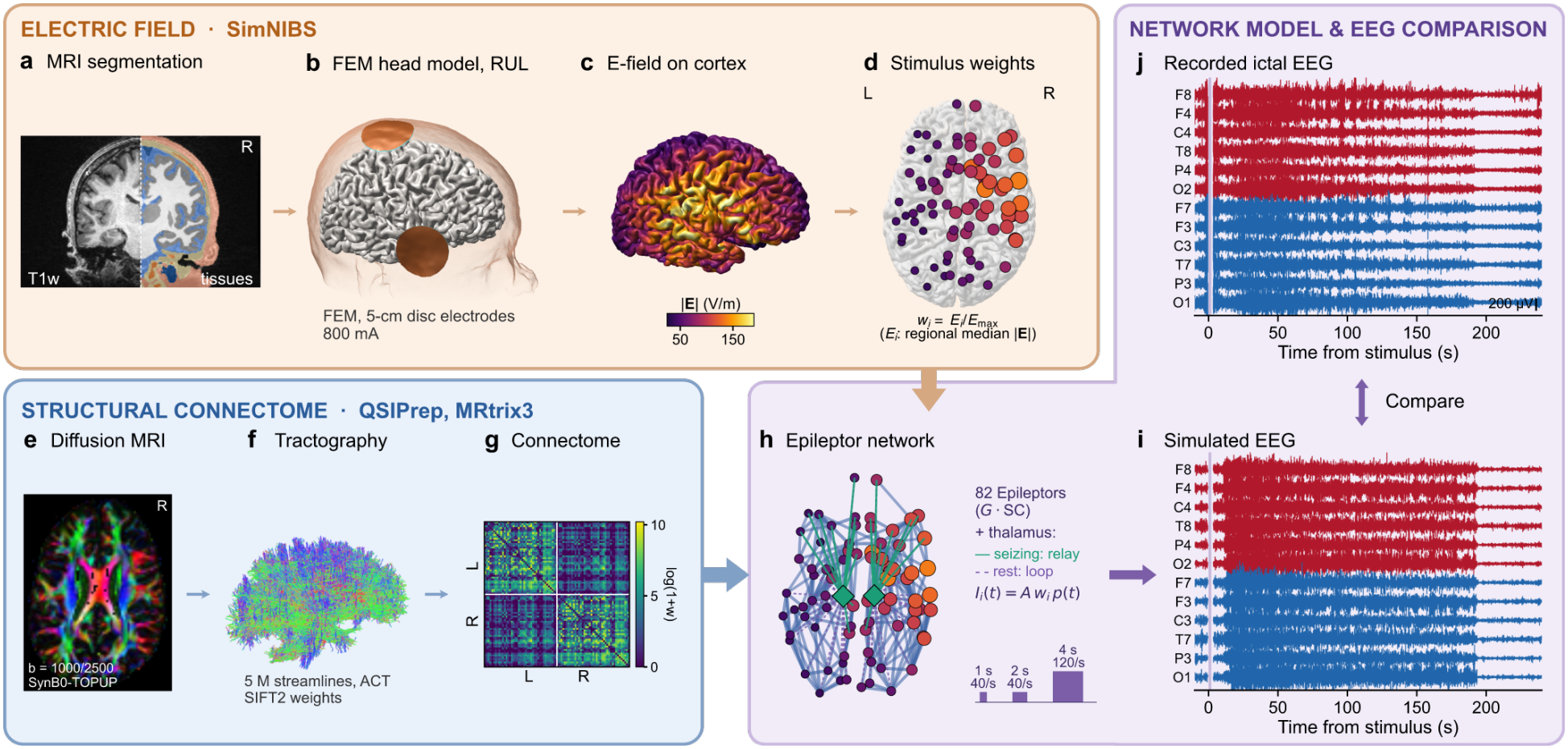
Pipeline. (a, b) Head model with RUL electrodes; (c) cortical E-field at 800 mA; (d) regional median, normalized to the stimulus weight *w*_*i*_. (e–g) Diffusion MRI, tractography, SIFT2 connectome. (h) Network of 82 Epileptors driven by the delivered trains; each thalamus (diamonds) relays the seizure to its mediodorsal and anterior-nucleus fields while seizing (green) and runs the background loop at rest (purple, dashed). (i) Simulated and (j) recorded scalp EEG of the threshold seizure, same channels, common average (red right, blue left).

### C. Network model

Each node was a six-variable Epileptor [6] in TVB 2.10 [8] (Fig. 1h): a fast discharge subsystem (*x*_1_, *y*_1_), a spike-wave subsystem (*x*_2_, *y*_2_), a slow permittivity variable *z*, and *g*, low-pass-filtered *x*_1_ that drives the spike-wave subsystem. Excitability *x*_0_ was uniform (*−*2.30), below an uncoupled node’s seizure threshold, such that the system cannot produce a spontaneous or noise-triggered seizure. Nodes interacted through saturating permittivity coupling onto the slow variable *z* [7] (*K*_*s*_*G* = *−*3.9) and `Difference` coupling of the spike-wave subsystem (*K*_*f*_ = 0.025). Each train of pulse frequency *f* and current *I* added *A*(*I*) *w*_*i*_ (*f/*40) to *x*_1_ and *x*_2_ of region *i*, with *w*_*i*_ = *E*_*i*_*/E*_max_ fixed by the 800-mA field and *A*(*I*) = *A*_800_ *I/*(800 mA), *A*_800_ = 0.14. A region was in the seizure state when the 2-s running maximum of *x*_1_ exceeded *−*0.3; it was recruited if this lasted *≥*10 s after the train, and directly recruited if it did so with all connections removed. Regions already seizing during a train (7 for the threshold train, all 82 for treatment) began with a recruited fraction *w*_*i*_, which scaled their outgoing coupling and EEG contribution and relaxed to 1 over 60 s.

Source localization suggests thalamocortical involvement in ECT ictal complexes [17] and mesial frontal sources in absence spike-wave [18]. As a hypothesis, each thalamus therefore drove *x*_2_ of its ipsilateral mediodorsal (prefrontal) and anterior-nucleus (cingulate) fields with its delayed *x*_2_ deviation from rest (gain *K* = 1.2); these projections supplemented the estimated connectome, whose thalamic connections were dominated by motor projections [19]. Three extensions shaped the time course: (i) Persistence: the spike-wave subsystem’s constant input (*I*_ext2_), its drive from *g* (*b*_*b*_), and its gain from *z* (*k*_*z*_) were raised (0.66, 4.04, 0.51; defaults 0.45, 2, 0.3), sustaining discharges until the seizure state ended; (ii) Slowing: the time constant of *y*_2_ (*τ* = 6) was multiplied by (1 + 3*u*), where *u* tracked the mean thalamocortical seizure state (80-s time constant), slowing the rhythm; (iii) Duration: a postictal variable *v*_*i*_, rising with the seizure state and decaying over 450 s, multiplied the drift rate *r* of *z* by (1 + 0.9*v*_*i*_) (*r* = 5.1 *×* 10^*−*6^ per model time unit). Additive noise on *x*_2_ and *y*_2_ (level 0.45), scaled by each region’s seizure state and divided by (1 + 3*u*), produced cycle-to-cycle variability. To reproduce the recorded amplitude modulation, the coupling and EEG output of the relay-driven fields were scaled by a recruitment gain 1+*m*(*t*), a shared narrowband process (period 10 s and SD 0.3 from the recorded envelope), removed with the thalami.

The three stimulus trains were simulated at their delivered times in TVB and a NumPy reimplementation (1 s = 100 model time units; stochastic Heun, 0.5-ms step), whose three-seed Epileptor ensembles agreed within 4 s in durations, 0.03 in map agreement, and 0.1 s in median onsets. Grid searches calibrated *x*_0_, *K*_*s*_*G, K*_*f*_, *A*_800_, and the extension constants to the titration outcome, durations, frequency slowing, and lateralization. These mechanisms were set from temporal, amplitude, and spectral features before spatial scoring: slowing by ictal frequency, noise by waveform regularity, *K* as the largest value keeping the driven regions’ termination within 5 s of the rest, and *r* by the durations.

### D. Corticothalamic background

A corticothalamic neural-mass module [20] supplied background EEG activity: an excitatory–inhibitory population per cortical region and, per hemisphere, relay and reticular populations of four nucleus groups projecting to their cortical fields. Its thalamic populations and the thalamic Epileptor node formed one thalamus in two modes: as the node’s seizure state rose, it removed the populations’ background input, so the seizing thalamus acted only through the relay (a burst-to-tonic switch). The module was fitted to the same-day eyes-closed resting EEG (alpha peak 8.25 vs. 8.5 Hz recorded) and to artifact-cleaned EEG from the 120 s under anesthesia before the first train (0.6–1.2-Hz slow waves, requiring cortical adaptation). Epileptor *x*_1_ drove the module weakly, without feedback. Inhibition rising with each region’s seizure state hyperpolarized cortex and relay, with a fast (6 mV, 60 s) and a slow, accumulating component (16 mV, 40 min) fitted to the recovery after the threshold seizure only. Each train also inhibited all cortex (7.5 mV, 20-s decay), fitted to the EEG after the subthreshold train.

### E. EEG comparison

Each cortical region’s EEG source combined *x*_2_ *− ax*_1_, scaled by its recruited fraction, with 0.38 *ϕ*_*e*_, the module’s cortical output, gated off while the region seized. The weight *a* = 0.2 matched the recorded 8–30 Hz power fraction, a criterion without spatial information, and 0.38 the recorded ratio of pre-stimulus background to early-ictal peak (0.56, 0.57). Sources were projected through a SimNIBS lead field of the same head model (dipoles normal to cortex, summed per region). A per-channel local source (random-phase surrogate of the channel’s simulated background, weight 0.49) represented activity finer than the regions and matched the recorded background coherence (0.42). Recorded and simulated EEG were re-referenced to the common average of the 55 analyzed channels. Identical processing quantified median-channel 1–20 Hz RMS; seizure end at postictal suppression (5-s smoothed RMS below 25% of the early-ictal peak for 5 s); postictal amplitude (0.5–40 Hz RMS 5–15 s after seizure end); the first spatial component’s dominant frequency (spectral peak, 0.75–8 Hz, 10-s windows) and regularity (autocorrelation at the first peak, 0.25–2 s); power lateralization, LI = (*R − L*)*/*(*R* + *L*) over 24 homologous pairs, as the median of 2-s windows within 1–11 s, 11–31 s, and 31 s to seizure end after the train; and signed spike and wave maps in four phases per seizure, whose agreement was |*r*| (one global sign) averaged over the eight maps. Comparators (same lead field) were 2000 random regional patterns and a shared oscillator with field-weighted (field only) or equal (equal gains) regional amplitudes.

## III. Results

### A. E-field and ictal EEG

At 800 mA the median gray-matter field was 59 V/m, with regional medians of 97 V/m on the right and 51 V/m on the left. Both seizures built up over 10–20 s, slowed from 4–6 to under 2 Hz, and ended abruptly, after 190 s (threshold seizure) and 155 s (treatment seizure; Fig. 2). Both were right-lateralized early and less so later, yet their averaged discharges formed a stable frontal-midline vs. posterior field (split-half *r ≥* 0.87; between seizures *r* = 0.8–0.99 after 10 s).

**Fig 2.**
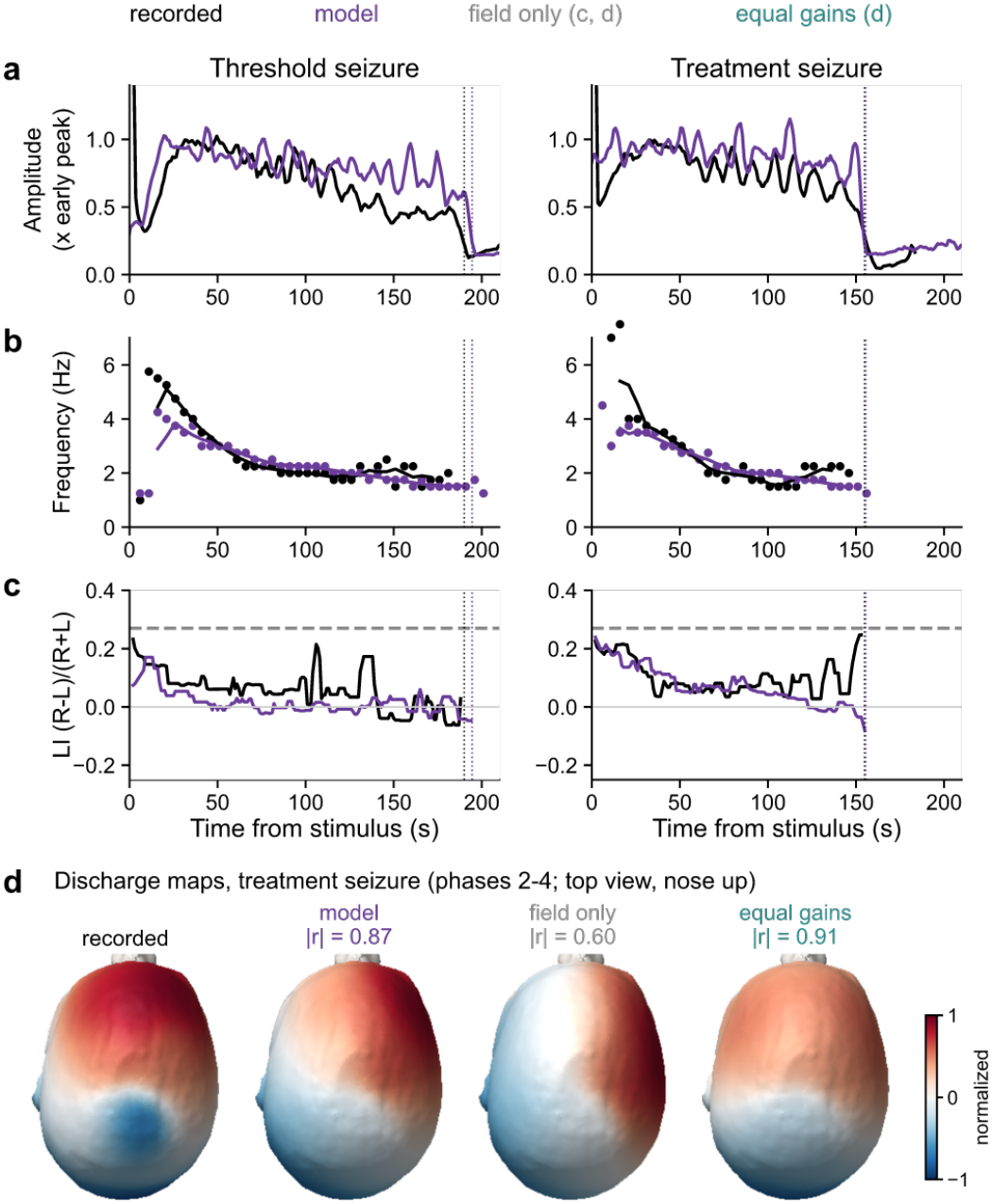
Recorded vs. simulated EEG, processed identically (dotted: seizure ends). (a) Amplitude relative to the early-ictal peak. (b) Dominant frequency (spectral peak; dots: 10-s windows). (c) Lateralization index; dashed: field-only comparator. (d) Discharge maps of the treatment seizure: mean of the spike and wave maps of phases 2–4, top view; |*r*| between these mean maps (text: mean |*r*| over the 8 maps and five seeds).

### B. Model time course

At *A*_800_ = 0.14 the 1-s train evoked no seizure, and the 2-s train evoked a seizure recruiting all 82 regions in every seed. Seven of the eight directly recruited regions, those with the strongest right-sided field, initiated this threshold seizure; after a 10-s latent period, it spread through the right hemisphere (median onset 14 s) and to the left (17 s; Fig. 3a). The treatment train directly recruited all 82 regions, leaving no distinct initiation set. Both seizures matched the recording in their EEG-measured durations (194, 192–197 s; 157, 153–160 s) and abrupt termination (Fig. 2a), and both ended in a suppressed but active postictal EEG (0.15, 0.16 of the early peak; recording 0.25, 0.07; without the thalamic populations 0.05, 0.02). Relative to the pre-stimulus background it was 0.36, 0.28 (recording 0.45, 0.12). Their waveforms were somewhat more regular than recorded (regularity 0.59, 0.51; recording 0.37, 0.43; without noise 0.90, 0.90). Their amplitude waxed and waned somewhat more than recorded (detrended variation 0.20, 0.19; recording 0.16, 0.16; without the fluctuation 0.08, 0.09). Their rhythm slowed as recorded, from 3.2, 3.8 Hz in the first 50 s (recording 4.3, 3.9) to 1.5, 1.6 Hz in the last 30 s (recording 1.75, 1.75), and tracked the recorded frequency (*r* = 0.60, 0.69; Fig. 2b).

**Fig 3.**
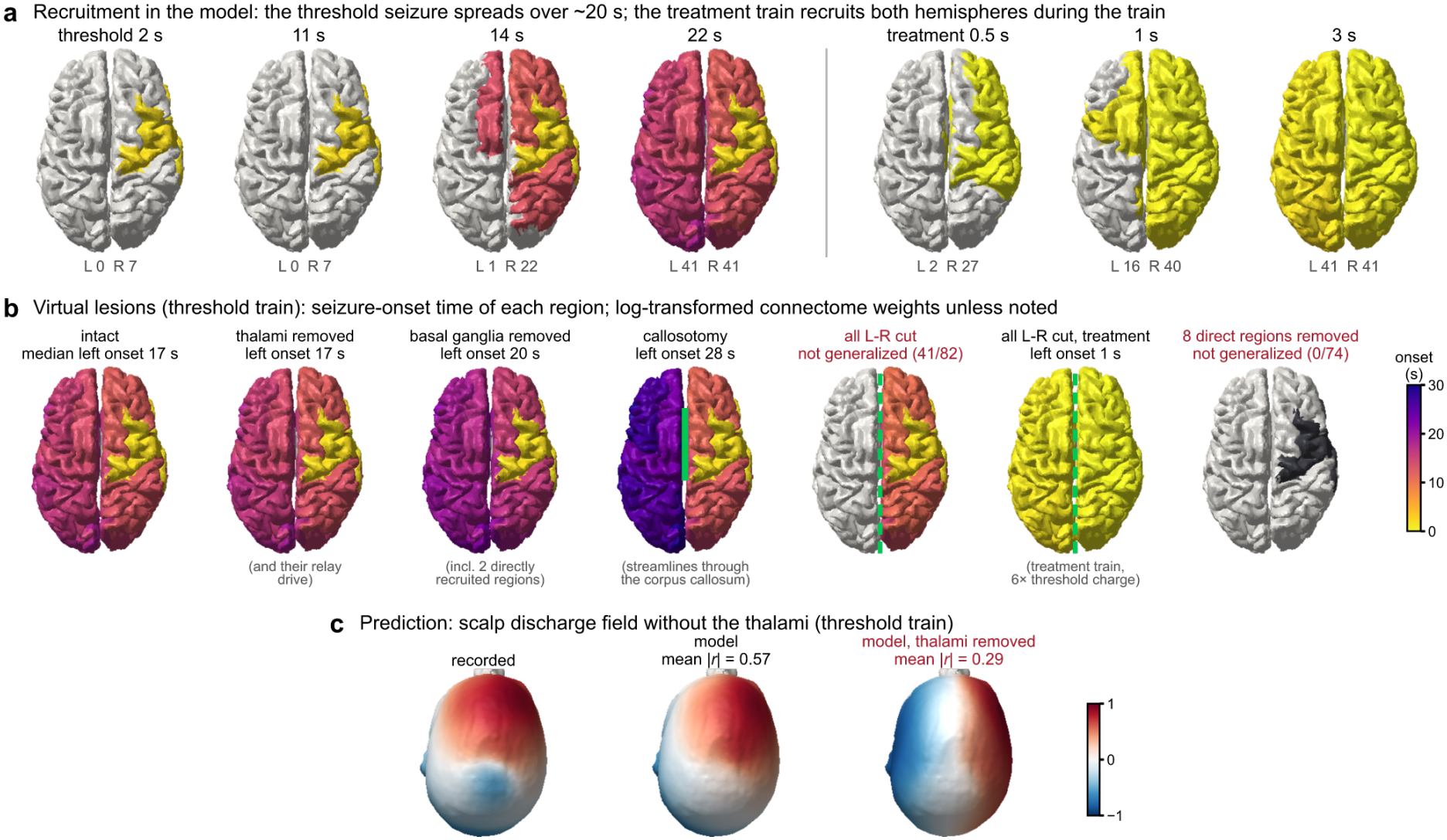
Model on the patient’s cortex (view from above, anterior up). (a) Recruitment of the threshold and treatment seizure; color = onset time; R/L: regions recruited. (b) Virtual lesions, threshold train unless noted: onset maps (titles: median left-region onset); lesioned regions dark gray, regions never reached light gray; green: callosotomy (solid) or all interhemispheric connections cut (dashed). (c) Prediction: mean discharge maps of the threshold seizure (phases 2–4; one seed); mean |*r*| over the 8 maps and two seeds.

### C. Spatial tests

The discharge maps agreed with the recording better than random patterns (median 0.34): mean |*r*| was 0.58 (0.56–0.60) in the threshold seizure and 0.70 (0.62–0.76) in the treatment seizure. That agreement rose to 0.75 and 0.84 without noise but fell to 0.29 and 0.28 without the thalamic relay. However, shared-oscillator comparators scored comparably or higher (field only 0.62, 0.59; equal gains 0.70, 0.81); the equal-gain map, a residual of canceling lead fields, was head-model sensitive. Lateralization followed the recording in the treatment seizure (LI +0.23, +0.17, +0.06; recording +0.20, +0.18, +0.08; Fig. 2c) and, more weakly, in the threshold seizure (+0.06, +0.05, 0.00; recording +0.19, +0.13, +0.05), whose early value (in no fit) fell to +0.02 without the stimulus-evoked inhibition. The noise-free network turned left (*−*0.03, *−*0.02, *−*0.06). Perturbing *K*, the noise level, and *K*_*s*_*G* by *±*20% preserved the titration and kept durations within 195– 202 and 157–163 s and map agreement within 0.55–0.63 and 0.64–0.80.

### D. Hypotheses from virtual lesions

In virtual lesions (Fig. 3b), cutting all interhemispheric connections confined the threshold seizure to the right hemisphere (not at the treatment dose), removing the eight directly recruited regions prevented it (restored at *A*_800_ = 0.15–0.16), and left regions were reached in order of their input from the right hemisphere (*ρ* = *−*0.95). A callosotomy (220,000 streamlines, 86% of the interhemispheric weight), in contrast, only delayed the left hemisphere, to a median of 28 s. Removing the thalamus (nodes and module populations) left recruitment nearly unchanged (median left onset 17 s) but lengthened the seizure by 13 s and turned the discharge field lateral, toward the field map (agreement 0.57 to 0.29; Fig. 3c).

## IV. Discussion

A field-driven Epileptor network with thalamocortical extensions reproduced the titration outcome, time course, and discharge topography of two ECT seizures in one participant. Within this model, the field and cortico–cortical connections governed initiation and generalization, whereas thalamocortical mechanisms governed scalp discharge topography and periictal EEG. This division, consistent with thalamic and frontal sources [17], [18], motivates testing whether thalamic involvement, rather than field strength alone, determines discharge topography.

### Limitations

The analysis included one participant and two seizures, which serve model development, not population inference. Relay targets and time-course extensions were set with the recording known, and the two held-out observations, the treatment seizure’s postictal suppression and the threshold seizure’s early lateralization, were matched only in part. Map agreement alone does not establish mechanism. The recruitment fluctuation was imposed. The pulse-rate-scaled stimulus envelope leaves frequency-dependent induction efficiency unvalidated, and the callosotomy outcome depended on weak, possibly spurious, remaining streamlines [19].

## V. Conclusion

A participant-specific, field-driven network reproduced features of two ECT seizures. With validation in larger cohorts, this framework could help individualize ECT dosing and clarify how seizures are induced and spread. Next steps are to estimate region-specific excitability and to test the model’s predictions prospectively across electrode placements and stimulus doses.

